# (Z)-Endoxifen Reprograms Dystrophic Muscle Toward Functional Recovery in Duchenne Muscular Dystrophy

**DOI:** 10.64898/2026.11.29.768955

**Authors:** Sandra S. Hammer, H. Lawrence Remmel, Scott M. Blackburn, Kylie Chiu, Madeleine Dagenais, Laurence A Neff, Olivier M. Dorchies, Steven C. Quay

**Affiliations:** Atossa Therapeutics, Inc. Seattle WA; Department of Pathology, University Medical Center Utrecht, Utrecht, the Netherlands; Taipei American School, 800 Chung Shan N. Rd, Taipei; St. Mary’s College 88 Second Line East, Sault Ste. Marie, On, Canada; Inserm U1055 / Université Grenoble-Alpes, France

**Keywords:** Duchenne Muscular Dystrophy, DMD, *mdx^5Cv^* mice, tamoxifen, (Z)-Endoxifen, muscle power, selective estrogen receptor modulators

## Abstract

Duchenne muscular dystrophy (DMD) is a progressive X-linked neuromuscular disorder characterized by repeated cycles of myofiber necrosis, inflammation, impaired regeneration, fibrosis, and loss of muscle function. Selective estrogen receptor modulators have shown disease-modifying potential in dystrophic muscle, but improved agents with greater potency and translational feasibility are needed. Here, we evaluated (Z)-endoxifen (ENDX), the primary pharmacologically active metabolite of tamoxifen and a selective estrogen receptor modulator/degrader, in the *mdx^5Cv^* mouse model of DMD across early and chronic phases of disease. Unless otherwise stated, only male *mdx^5Cv^* mice were used. In juvenile *mdx^5Cv^* mice, ENDX was administered from postnatal day 14 to 36 at doses of 1, 3, 10, or 30 mg/kg, subcutaneously through day 24 and then through oral administration through drug-supplemented diet, with endpoints including body weight and composition, plasma creatine kinase, organ weights, and muscle histopathology. In adult *mdx^5Cv^* mice, ENDX was administered for 12 weeks at doses of 3 or 10 mg/kg, through oral administration through drug-supplemented diet, with assessment of motor performance, body composition, plasma biomarkers, and in situ triceps muscle contractile function. ENDX was well tolerated at all tested doses, with no treatment-related morbidity, mortality, or overt organ toxicity. In juvenile mice, treatment favorably shifted body composition toward wild-type lean/fat mass ratios, reduced plasma creatine kinase, and decreased soleus centronucleated fibers, consistent with attenuation of early myonecrosis. In adult dystrophic mice, ENDX restored grid-hanging performance to near wild-type levels, normalized absolute phasic force, increased normalized phasic and tetanic force, and improved integrated muscle power output. Treatment also prolonged twitch time-to-peak and half-relaxation time, indicating a shift toward slower, fatigue-resistant contractile kinetics. Compared with tamoxifen at equivalent dosing, ENDX showed evidence of superior functional benefit, although comparator group sizes remain limited in this interim analysis. Together, these data identify ENDX as a potent, well-tolerated therapeutic candidate that improves structural, biochemical, and functional indices of dystrophic muscle pathology in *mdx^5Cv^* mice and support continued translational development for DMD.

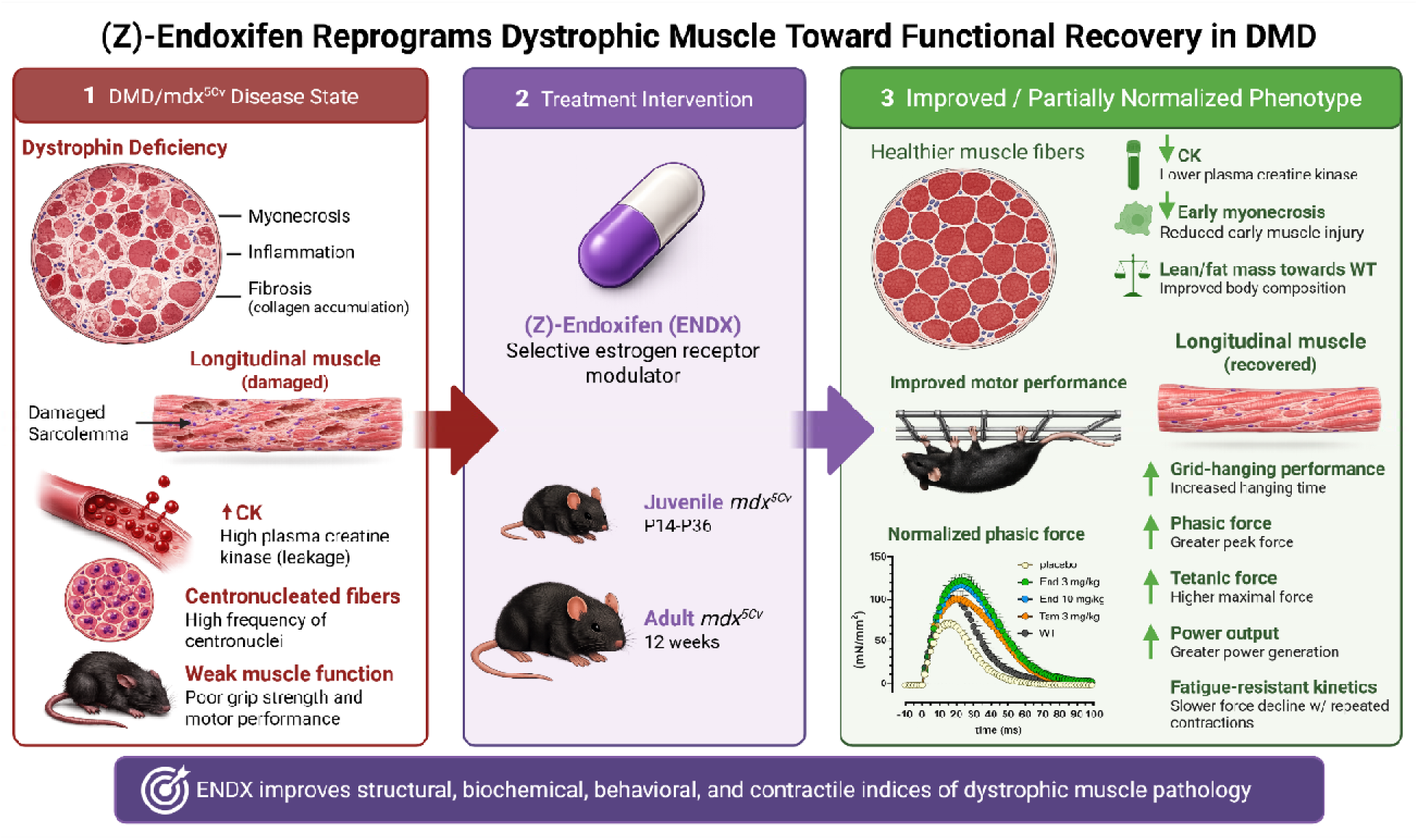

**Graphical abstract:** (Z)-endoxifen (ENDX), a selective estrogen receptor modulator/degrader, was evaluated in juvenile and adult *mdx^5Cv^* mice as a therapeutic intervention for dystrophic muscle pathology. ENDX reduced biochemical and histological markers of muscle injury, improved body composition, enhanced grid-hanging performance, and increased phasic force, tetanic force, and muscle power output, supporting functional improvement toward a healthier dystrophic muscle phenotype.

## Background

Duchenne muscular dystrophy (DMD) is a severe, progressive, X-linked neuromuscular disorder caused by loss-of-function mutations in the dystrophin gene, resulting in absence of functional dystrophin protein. Dystrophin is essential for maintaining sarcolemma stability during repeated cycles of muscle contraction and relaxation (Petrof et al., 1993). In its absence, dystrophic myofibers become highly susceptible to contraction-induced injury, initiating a pathogenic cascade characterized by myofiber necrosis, chronic inflammation, cycles of degeneration and regeneration, progressive fibrosis, and eventual loss of muscle mass and force-generating capacity (Allen et al., 2016). The clinical course of DMD is therefore driven not only by the primary genetic defect, but also by secondary pathological processes that amplify muscle damage and progressively impair motor function.

An early episode of marked myonecrosis in the first weeks of life is followed by a chronic phase of ongoing low-grade necrosis, active regeneration, and persistent inflammation. Over time, regeneration becomes insufficient to offset muscle damage, leading to muscle wasting, fibrosis, and functional decline (Beastrom et al., 2011; Dorchies et al., 2015). The *mdx^5Cv^* mouse recapitulates this pathological course, as does the original *mdx* model, and its low frequency of dystrophin-positive revertant fibers makes it a stringent preclinical model for evaluating therapies aimed at restoring dystrophin expression or preserving muscle function by targeting downstream disease mechanisms (Danko et al., 1992; de Souza Leite et al., bioRxiv [Preprint]. 2025 Mar 14:2025.03.12.642857. doi: 10.1101/2025.03.12.642857. /2025; Iyer et al., 2018; Puttini et al., 2009).

Selective estrogen receptor modulators have emerged as promising candidates for modifying dystrophic muscle pathology. Tamoxifen has previously demonstrated protective effects in dystrophic muscle, including reductions in necrosis and inflammation and improvements in muscle performance (Dorchies et al., 2013; Botti et al., 2022). While a phase 3 clinical trial did not meet its endpoints, there were trends towards efficacy including indications of improvements in cardiac function (Henzi et al., 2024; Henzi et al., 2023; Zwingli et al., 2026). Z-endoxifen, hereafter referred to as ENDX, is also known as Z-4-hydroxy-N-desmethyltamoxifen and is the most pharmacologically active metabolite of tamoxifen (Goetz et al., 2008). ENDX functions as a selective estrogen receptor modulator/degrader (Wu et al., 2009). Because of its greater pharmacologic potency, ENDX may provide equal or superior therapeutic benefit at lower doses, with the potential for improved tolerability and translational applicability (Johnson et al., 2004). These properties make ENDX a compelling candidate for further preclinical development in DMD.

The present preclinical program was designed to evaluate ENDX across distinct phases of dystrophic disease progression in *mdx^5Cv^* mice. Juvenile studies were conducted to determine whether ENDX could attenuate the initial wave of myonecrosis and early inflammatory pathology, a critical period during which muscle damage and regenerative remodeling are first established. In these studies, dystrophic pups were treated from postnatal day 14 to postnatal day 36, spanning the window during which the soleus muscle first develops necrotic lesions. Adult studies were conducted to assess the effects of ENDX during the chronic disease phase, with emphasis on safety, motor performance, muscle contractile function, body weight and composition, and biochemical evidence of muscle injury. Adult *mdx^5Cv^* mice were treated for approximately three months, enabling evaluation of both functional recovery and muscle force-generating capacity in established dystrophic disease.

This dual-cohort design provides a broad assessment of ENDX activity across biologically distinct stages of DMD pathology. The juvenile cohort addresses whether treatment can reduce early myofiber damage, as reflected by plasma creatine kinase and centronucleated fiber burden, while the adult cohort tests whether treatment can restore clinically meaningful muscle performance and contractile output after chronic dystrophic pathology is established. By integrating biochemical, histological, behavioral, and ex vivo muscle physiology endpoints, the study was structured to generate a translationally relevant efficacy package and to determine whether ENDX can modify core pathological and functional features of dystrophic muscle disease, and to inform the design of confirmatory studies.

## Materials and Methods

### Study design

The efficacy and tolerability of ENDX were evaluated in the *mdx^5Cv^* model of DMD. Two complementary studies were conducted to assess ENDX across distinct phases of dystrophic disease. In Experiment 1, juvenile *mdx^5Cv^* mice were treated during the early postnatal phase of initial myonecrosis. In Experiment 2, adult *mdx^5Cv^* mice were treated during established chronic disease to assess motor function, muscle force, body composition, biochemical markers of muscle injury, and safety. C57BL/6J wild-type mice served as non-dystrophic controls, and tamoxifen was included as the active comparator.

### Test article and formulation

ENDX, chemically identified as Z-4-hydroxy-N-desmethyltamoxifen, was supplied as an off-white powder with a purity of 99.2% and stored at room temperature protected from light. Depending on the experiment, ENDX was administered either via an injected formulation or via a drug-supplemented chow. Tamoxifen was administered at 3 mg/kg as a comparator, using the same methods of administration and schedule as ENDX. A multicomponent injectable formulation was used to enable accurate dosing of ENDX and tamoxifen in pups before weaning. For accurate administration to pups before weaning, drugs were dissolved in N-methyl-2-pyrrolidone (NMP) at 10-fold target concentration before being diluted in 9 volumes of a mixture consisting of 6 vol. ultrapure water, 2 vol. PEG 400, and 1 vol. Kolliphor/Solutol HS15. Placebo consisted of water:PEG:Kolliphor:NMP (6:2:1:1) without drug. Formulations were aliquoted, stored at −20°C, thawed on dosing days, and used within 2 h. For oral administration through drug-supplemented diet. Placebo chow was prepared in the same manner as drug-supplemented chow, without the addition of drug.

### Animals

*mdx^5Cv^* dystrophic mice and C57BL/6J wild-type controls were bred in-house and maintained under specific pathogen-free conditions at the University of Geneva. Procedures involving mice were reviewed by the veterinary office of Geneva and authorized under the license number GE443. The *mdx^5Cv^* model was selected because it reproduces key DMD-like pathological features, including myonecrosis, inflammation, impaired regeneration, fibrosis, progressive motor dysfunction, and reduced muscle force, with a low frequency of expression of revertant fibers (Danko et al., 1992). Juvenile pups began dosing at postnatal day 14; adult mice began dosing at approximately 12 weeks of age. Animals were housed in enriched cages with ad libitum access to standard chow and sterile water. All animals were monitored daily for clinical condition and welfare.

### Juvenile treatment study

To evaluate effects on early myonecrosis, *mdx^5Cv^* pups were treated from postnatal day 14 to postnatal day 36. ENDX, tamoxifen or placebo were administered by daily subcutaneous injection from postnatal day 14 to 24, followed by oral administration through drug-supplemented diet from postnatal day 25 to 36. Treatment groups included wild-type placebo controls, *mdx^5Cv^* placebo controls, *mdx^5Cv^* mice receiving ENDX at doses of 1, 3, 10, or 30 mg/kg, and *mdx^5Cv^* mice receiving tamoxifen at doses of 3 mg/kg. Group sizes ranged from 6 to 8 animals. Subcutaneous dosing volume was equivalent to 0.3% of body weight. For dietary dosing, chow was supplemented at 10-fold the target dose, assuming daily solid food intake of approximately 10% of body weight.

### Adult treatment study

To evaluate ENDX in established dystrophic disease, adult *mdx^5Cv^* mice underwent a 4-week pretreatment acclimatization period for the grid hanging test and were then allocated to treatment groups based on body weight, plasma creatine kinase, and baseline motor performance. Animals received drug-supplemented diets for approximately 3 months. For dietary dosing, chow was supplemented at 10-fold the target dose, assuming daily solid food intake of approximately 10% of body weight. Groups included wild-type placebo controls, *mdx^5Cv^* placebo controls, *mdx^5Cv^* mice receiving ENDX at doses of 3 or 10 mg/kg, and *mdx^5Cv^* mice receiving tamoxifen at doses of 3 mg/kg. Group sizes were 3 wild-type controls, 6 dystrophic placebo controls, 6 ENDX 3 mg/kg mice, 5 ENDX 10 mg/kg mice, and 2 tamoxifen-treated mice.

### Clinical observations, body weight, and body composition

Animals were observed daily for mortality, morbidity, coat condition, behavior, wounds, bleeding, and other signs of distress. Body weight was recorded daily during the juvenile injection phase and twice weekly thereafter; adult body weight and food intake in adults were recorded weekly. Body composition was assessed using an EchoMRI-700 machine, with lean and fat mass expressed relative to body weight.

### Plasma creatine kinase

Plasma creatine kinase activity was measured as a biomarker of skeletal muscle membrane damage and myonecrosis. Blood samples were collected at baseline and endpoint where applicable, and CK activity was quantified using a commercial assay.

### Histology and tissue assessment

Skeletal muscles and selected organs were collected at necropsy. The soleus was prioritized for juvenile histological analysis because it is among the earliest muscles to develop necrotic lesions in *mdx^5Cv^* mice. Transverse cryosections were stained with hematoxylin and eosin, and centronucleated fibers were quantified as an index of prior degeneration-regeneration. Additional analyses included or were planned for the extensor digitorum longus, diaphragm, and markers of regeneration and inflammation. Relative organ weights, including skeletal muscle, liver, and kidney weights, were used to assess potential treatment-associated toxicity.

### Motor function

Adult motor performance was assessed weekly using the horizontal grid hanging test. Mice were placed on a grid that was gently inverted, and hanging duration or ability to climb onto the grid was recorded. Testing was repeated until animals failed to maintain grip for more than 10 s, with a maximum score of 900 s (van Putten et al., 2010).

### Ex vivo muscle contractility

At study termination, mice were deeply anesthesized: after a short induction with isoflurane (3% in air; 1L/min), mice were injected i.p. with 1% body weight of a Urethane-Diazepam-Buprenorphin mixture (final dosing: urethane 1.5 g/kg, diazepam (as Valium®) 5 mg/kg, buprenorphin (as Temgesic®) 0.1 mg/kg). Triceps muscle contractile function was then assessed in situ using electrical stimulation consisting of 0.5 ms square wave pulses of variable intensity and frequency. Phasic contractions were elicited, and both absolute and cross-sectional-area-normalized force were measured. Tetanic force was determined by sequential stimulation at increasing frequencies to assess maximal force-generating capacity.

### Contraction kinetics and power output

Phasic contraction traces were analyzed for time-to-twitch peak and half-relaxation time to assess contraction and relaxation kinetics. Muscle power output was estimated from the area under the curve of phasic force traces and analyzed as absolute and normalized values.

### Euthanasia

Animals were euthanized in accordance with Swiss Federal Law on Animal Welfare. Scheduled euthanasia was performed by exsanguination under deep anesthesia-analgesia. Animals meeting predefined humane endpoints, including weight loss greater than 15% in one-week, impaired feeding or drinking, bleeding, wounds, or loss of response to stimulation, were euthanized by pentobarbital overdose.

### Statistical analysis

Data are presented as mean ± SEM. Statistical analyses were performed using GraphPad Prism 10. Treated groups were compared with dystrophic placebo controls using one-way ANOVA followed by Dunnett’s multiple-comparison test. Statistical significance was reported where applicable.

## Results

### ENDX was well tolerated in juvenile and adult *mdx^5Cv^* mice

ENDX was well tolerated across all doses tested in both juvenile and adult *mdx^5Cv^* mice. No treatment-related morbidity, mortality, or adverse clinical signs were observed. Daily welfare scores remained low throughout the study, and no animals required premature euthanasia due to treatment-related adverse events.

### ENDX improved body composition and reduced markers of early myonecrosis in juvenile *mdx^5Cv^* mice

In juvenile *mdx^5Cv^* mice treated from postnatal day 14 to 36, ENDX produced favorable changes in body composition. Although body weight gain trended lower in ENDX-treated animals, lean mass increased and fat mass decreased relative to dystrophic placebo controls, shifting body composition toward values observed in wild-type mice. These effects were statistically significant at several ENDX doses, whereas tamoxifen did not produce comparable changes in body composition (Figure 3-6).

**Figure 1.**
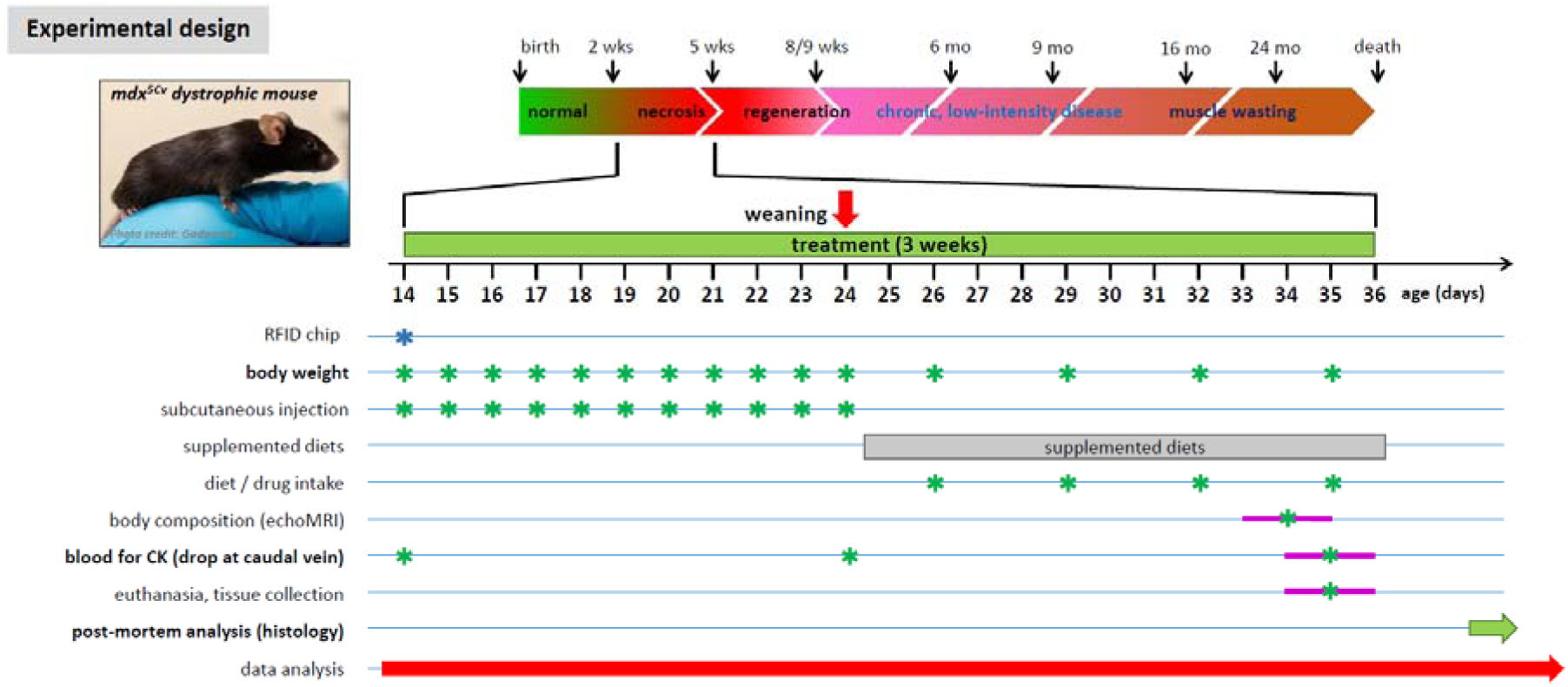
Study design schedule (Exp. 1 - Pups)

**Figure 2.**
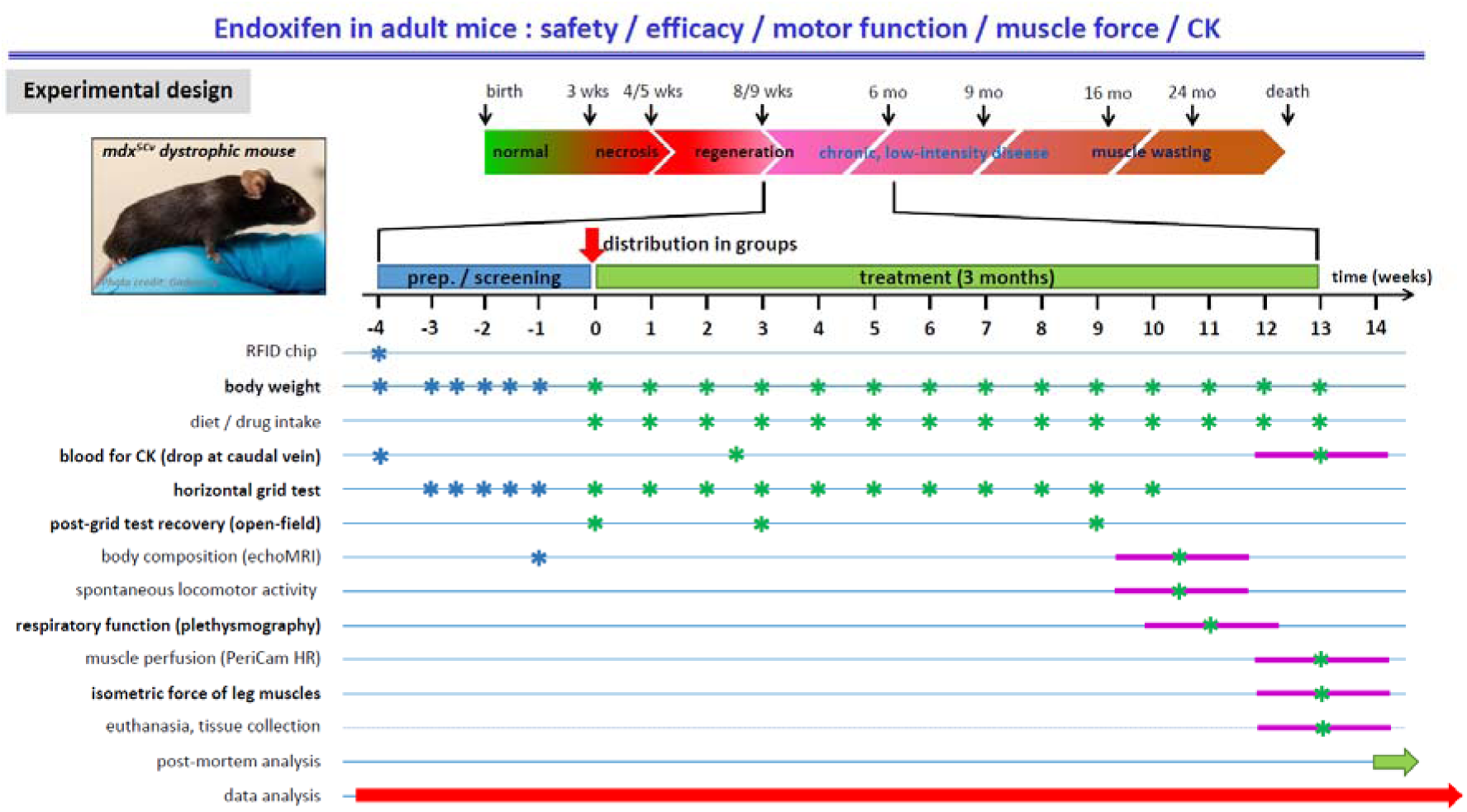
Study design schedule (Exp. 2 - Adults)

**Figure 3.**
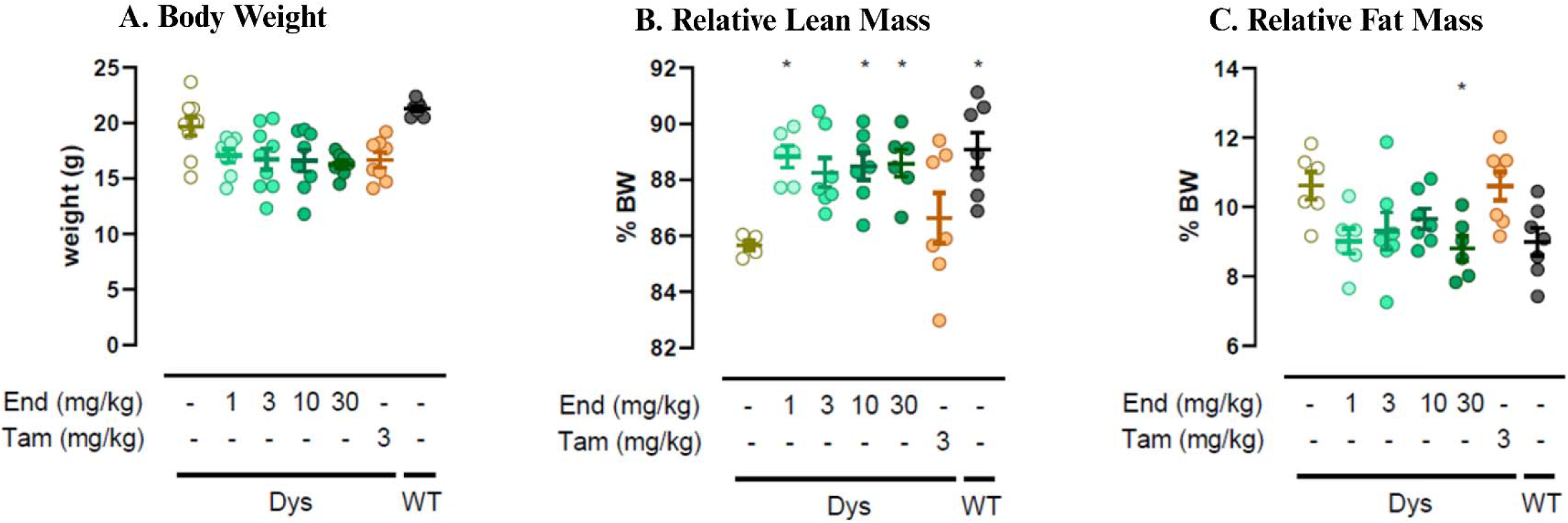
Effects of ENDX on Body Weight and Body Composition (Exp. 1 – Pups). **A.** Body weight (g), measured at study termination in dystrophic (Dys) mice treated with endoxifen (End) (1, 3, 10, or 30 mg/kg), tamoxifen (3 mg/kg), or vehicle, and in untreated wild-type (WT) controls. Each point represents an individual animal; horizontal bars indicate mean ± SEM. Endoxifen-treated groups showed a trend toward reduced body weight compared with vehicle-treated dystrophic controls, with no statistically significant differences observed. **B.** Lean mass expressed as percentage of body weight (% BW) in dystrophic (Dys) mice treated with endoxifen (End) (1, 3, 10, or 30 mg/kg), tamoxifen (3 mg/kg), or vehicle, and in untreated wild-type (WT) controls. Each point represents an individual animal; horizontal bars indicate mean ± SEM. Endoxifen-treated groups showed increased lean mass relative to vehicle-treated dystrophic controls, approaching values observed in wild-type animals. *p*<0.05 versus vehicle-treated dystrophic controls. **C.** Fat mass expressed as percentage of body weight (% BW) in dystrophic (Dys) mice treated with endoxifen (End) (1, 3, 10, or 30 mg/kg), tamoxifen (3 mg/kg), or vehicle, and in untreated wild-type (WT) controls. Each point represents an individual animal; horizontal bars indicate mean ± SEM. Endoxifen-treated groups showed reduced fat mass relative to vehicle-treated dystrophic controls, with values approaching those observed in wild-type animals. *p*<0.05 versus vehicle-treated dystrophic controls. Data were generated using an EchoMRI-700 machine.

**Figure 4.**
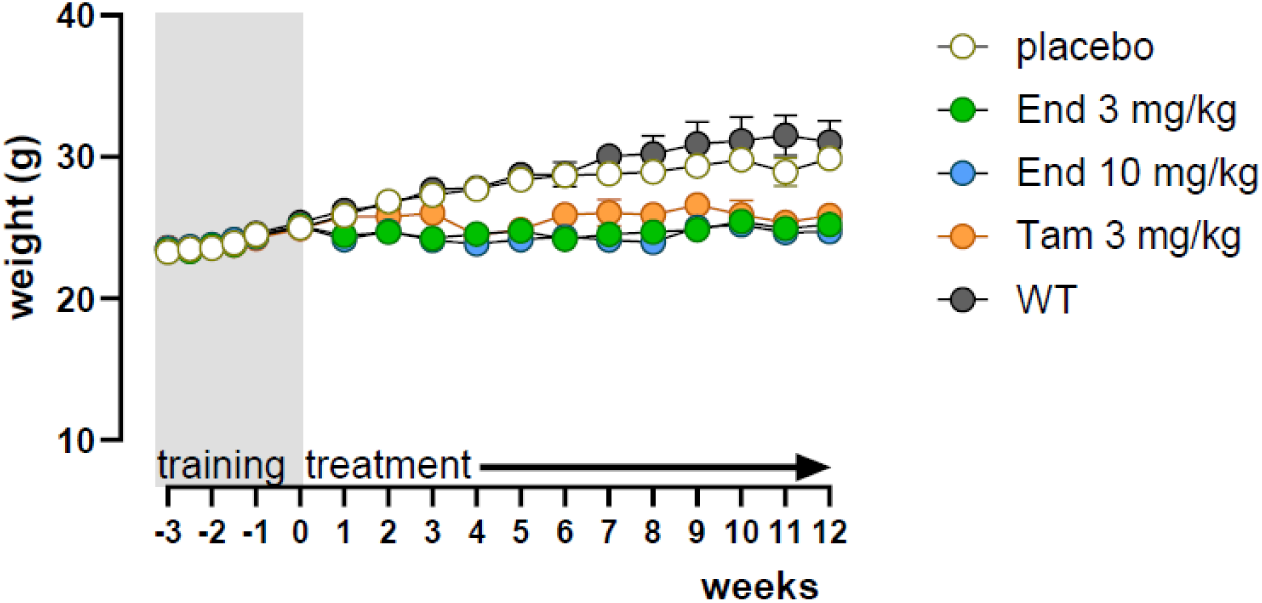
Body Weight (Exp. 2 – Adults) Body weight (g) measured over time in dystrophic mice treated with endoxifen (End) (3 or 10 mg/kg), tamoxifen (3 mg/kg), or placebo, and in wild-type (WT) controls. Animals underwent a training period prior to initiation of treatment (week 0). Data are presented as mean ± SEM. Treatment with selective estrogen receptor modulators (endoxifen and tamoxifen) was associated with reduced weight gain compared with placebo-treated dystrophic controls over the study period.

**Figure 5.**
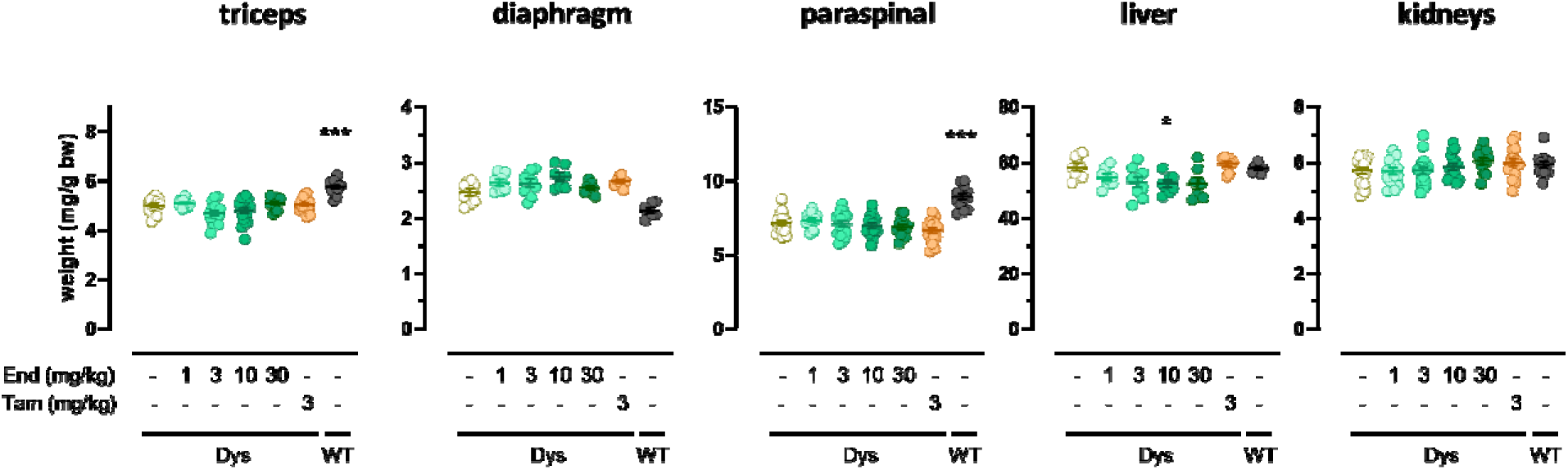
Organ Weights (Exp. 1 – Pups) Relative organ weights (mg/g body weight) for triceps, diaphragm, paraspinal muscle, liver, and kidneys in dystrophic (Dys) mice treated with endoxifen (End) (1, 3, 10, or 30 mg/kg), tamoxifen (3 mg/kg), or vehicle, and in untreated wild-type (WT) controls. Each point represents an individual animal; horizontal bars indicate mean ± SEM. Endoxifen treatment had no meaningful effect on skeletal muscle or kidney weights. A slight decrease in relative liver weight was observed at select doses, with no clear dose-dependent trend. \**p*<0.05, \*\*\**p*<0.0001 versus vehicle-treated dystrophic controls.

**Figure 6.**
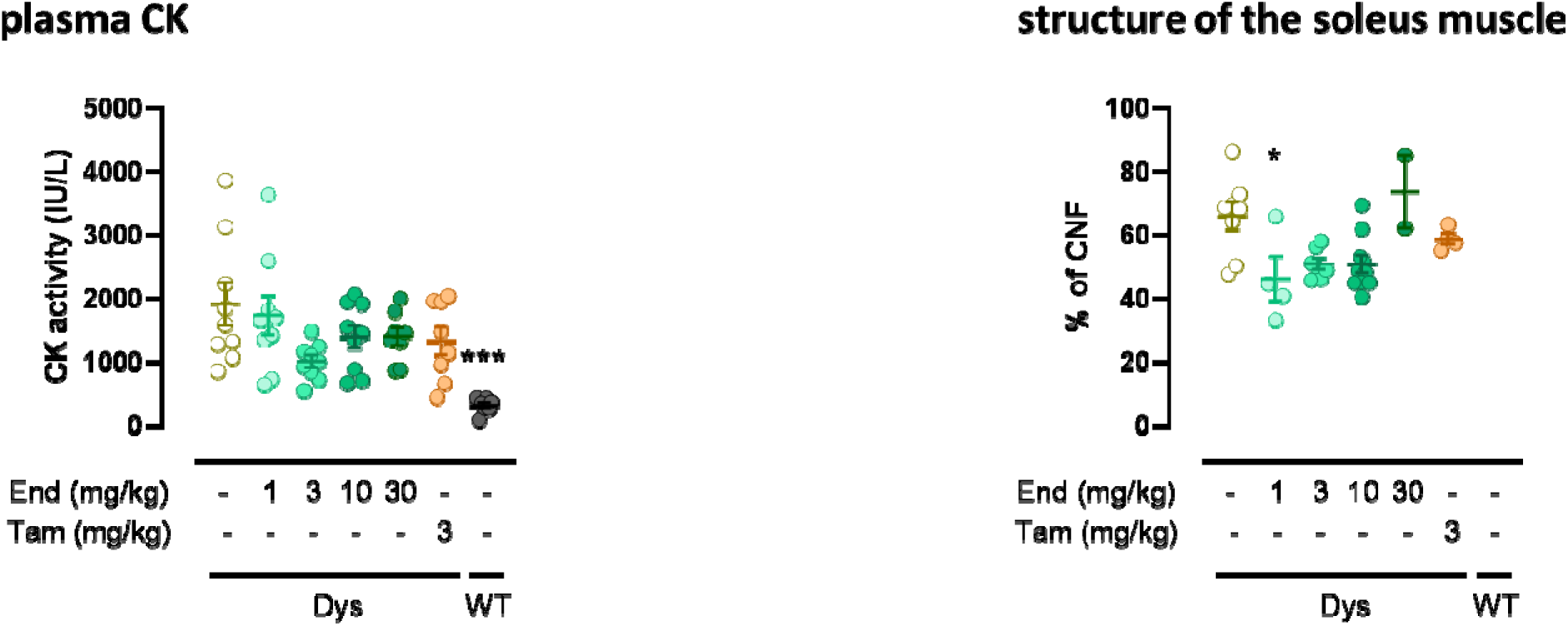
Plasma Creatine Kinase (CK) and Soleus Muscle Structure (Exp. 1 – Pups) Plasma CK activity (IU/L; left panel) and percentage of centronucleated fibers (CNF; right panel) in the soleus muscle of dystrophic (Dys) mice treated with endoxifen (End) (1, 3, 10, or 30 mg/kg), tamoxifen (3 mg/kg), or vehicle, and in untreated wild-type (WT) controls. Each point represents an individual animal; horizontal bars indicate mean ± SEM. Endoxifen treatment was associated with reduced plasma CK levels compared with vehicle-treated dystrophic controls, indicating decreased muscle damage. A reduction in CNF was also observed, suggesting decreased myonecrosis and/or regeneration activity. \**p*<0.05, \*\*\**p*<0.001 versus vehicle-treated dystrophic controls.

In juvenile mice, ENDX had no meaningful effect on skeletal muscle, kidney, diaphragm, or paraspinal muscle weights. Relative liver weight was modestly lower at some dose levels, with no consistent dose–response pattern or associated gross organ abnormalities (Figure 7).

**Figure 7.**
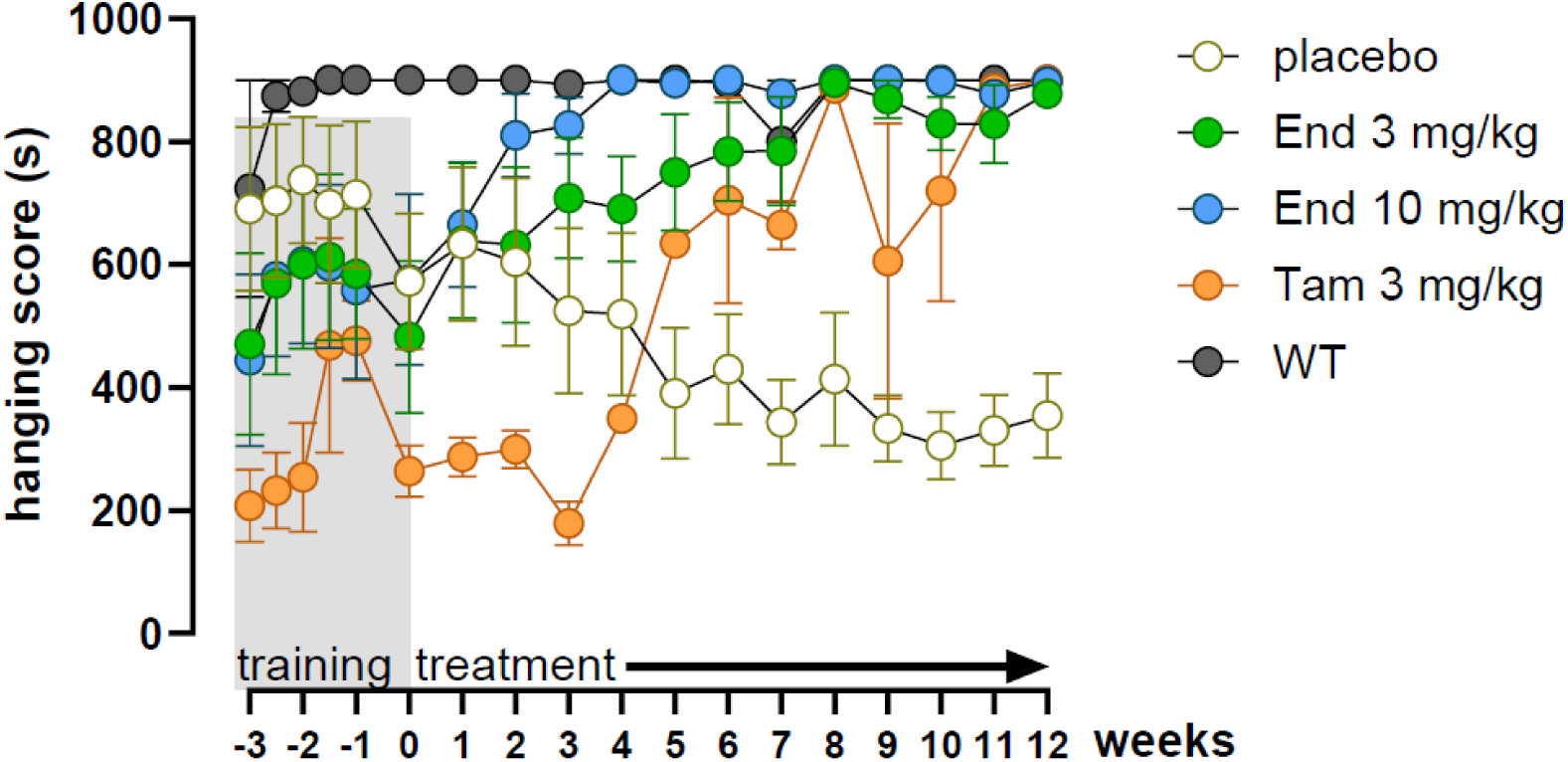
Grid Hanging Test Performance (Exp. 2 – Adults) Hanging score (seconds) measured over time in dystrophic mice treated with endoxifen (End) (3 or 10 mg/kg), tamoxifen (3 mg/kg), or placebo, and in wild-type (WT) controls. Animals underwent a training period prior to initiation of treatment (week 0). Data are presented as mean ± SEM. Motor function declined over time in placebo-treated dystrophic mice, whereas treatment with endoxifen or tamoxifen improved performance, with values approaching those observed in wild-type controls.

ENDX also reduced biochemical and histological indices of early muscle injury. Plasma creatine kinase activity trended lower in ENDX-treated dystrophic pups, approaching wild-type levels and indicating reduced systemic muscle damage (Figure 8). Histological analysis of the soleus muscle showed a reduction in centronucleated fibers, with a statistically significant decrease at 1 mg/kg ENDX, consistent with attenuation of early myonecrosis and/or reduced regenerative turnover.

**Figure 8.**
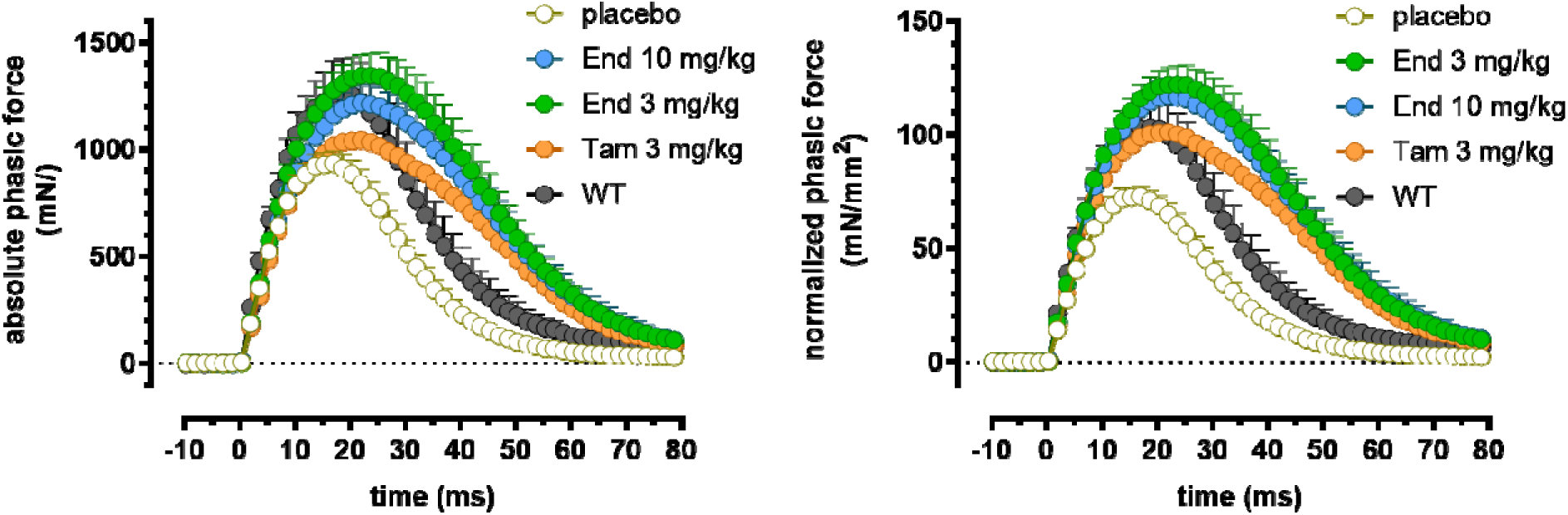
Phasic Force (Exp. 2 – Adults) Representative traces of absolute (left panel) and normalized (right panel) phasic force of the triceps muscle in dystrophic mice treated with endoxifen (End) (3 or 10 mg/kg), tamoxifen (3 mg/kg), or placebo, and in wild-type (WT) controls. Muscle contractions were elicited by electrical stimulation, and force was recorded over time. Endoxifen-treated mice showed increased phasic force compared with placebo-treated dystrophic controls, with values approaching or exceeding those observed in wild-type animals.

### ENDX restored motor performance in adult dystrophic mice

Adult *mdx^5Cv^* mice displayed impaired grid-hanging performance relative to wild-type controls during the pretreatment training phase. Over the 12-week treatment period, motor function declined in dystrophic placebo-treated mice. In contrast, ENDX treatment at 3 and 10 mg/kg improved grid-hanging performance, restoring values toward wild-type levels. Tamoxifen showed a similar directional effect, although interpretation was limited by the small comparator group size (Figure 9).

**Figure 9.**
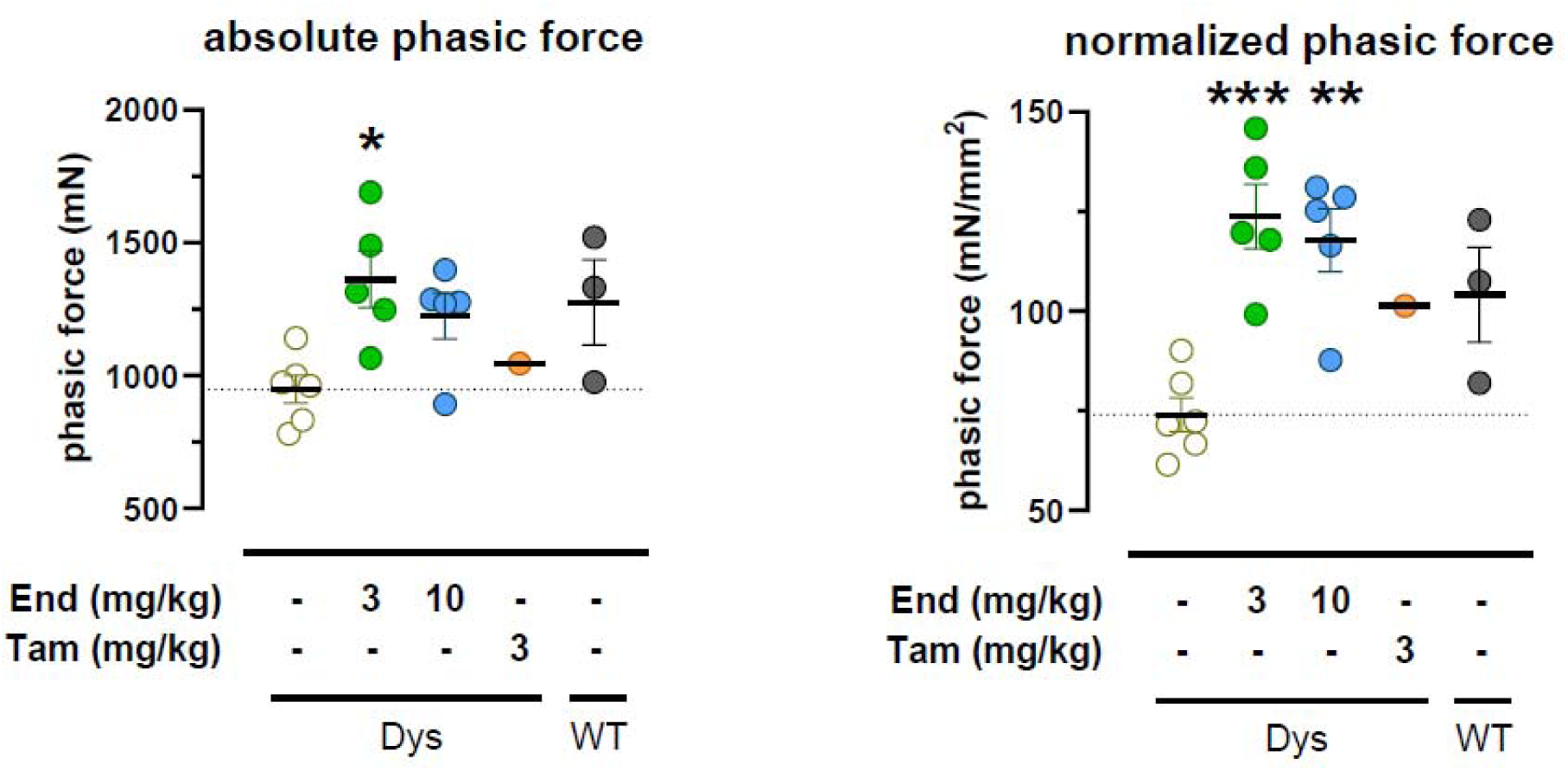
Phasic Force (Alternate View) (Exp. 2 – Adults) Absolute (left panel) and normalized (right panel) peak phasic force of the triceps muscle in dystrophic (Dys) mice treated with endoxifen (End) (3 or 10 mg/kg), tamoxifen (3 mg/kg), or placebo, and in wild-type (WT) controls. Each point represents an individual animal; horizontal bars indicate mean ± SEM. Endoxifen treatment increased phasic force compared with placebo-treated dystrophic controls, with normalized values approaching or exceeding those observed in wild-type animals, \**p*<0.05, \*\**p*<0.001, \*\*\**p*<0.0001 versus placebo-treated dystrophic controls.

### ENDX normalized phasic force and increased muscle power output

In adult dystrophic mice, ENDX increased absolute peak phasic force to approximately wild-type levels. At both 3 and 10 mg/kg, ENDX significantly increased normalized peak phasic force versus dystrophic placebo, with group means numerically higher than the wild-type mean (Figures 10 and 11). Both doses also significantly increased the absolute and normalized areas under the phasic force–time curve versus dystrophic placebo, with group means numerically higher than the corresponding wild-type means (Figure 13).

**Figure 10.**
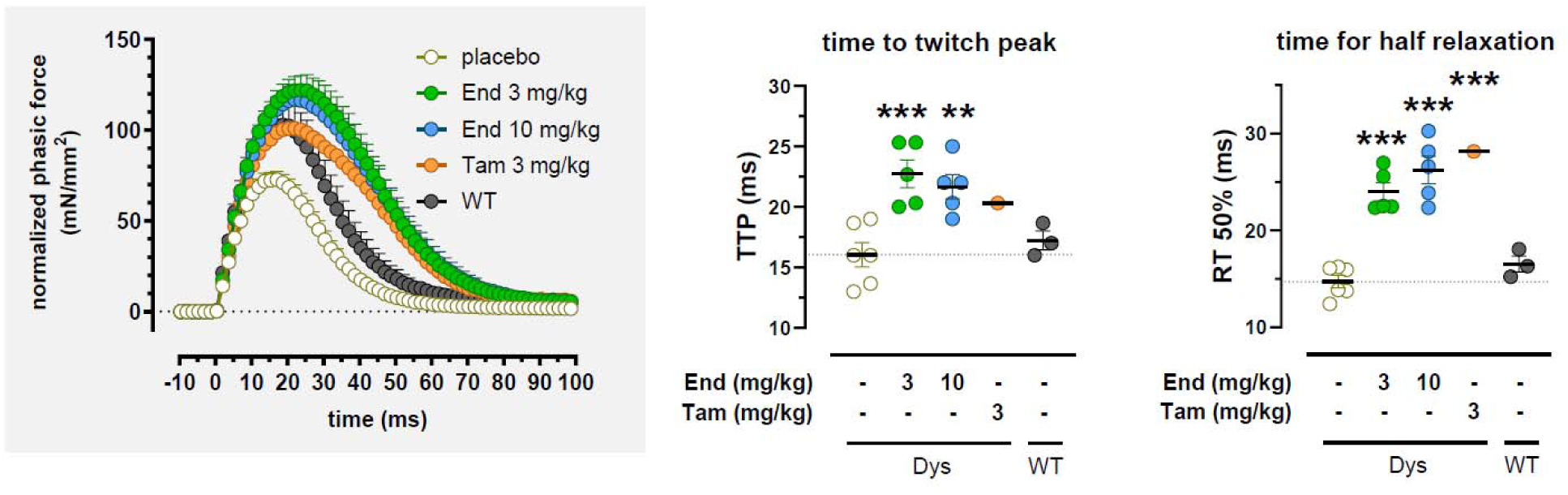
Time to Twitch Peak and Half-Relaxation (Exp. 2 – Adults). Representative traces of normalized phasic force over time (left panel), time to twitch peak (TTP; middle panel), and time for half-relaxation (RT50%; right panel) in dystrophic (Dys) mice treated with endoxifen (End) (3 or 10 mg/kg), tamoxifen (3 mg/kg), or placebo, and in wild-type (WT) controls. Each point represents an individual animal; horizontal bars indicate mean ± SEM. Endoxifen treatment increased TTP and RT50% compared with placebo-treated dystrophic controls, consistent with slower contraction kinetics. \**p*<0.05, \*\**p*<0.001, \*\*\**p*<0.0001 versus placebo-treated dystrophic controls.

**Figure 11.**
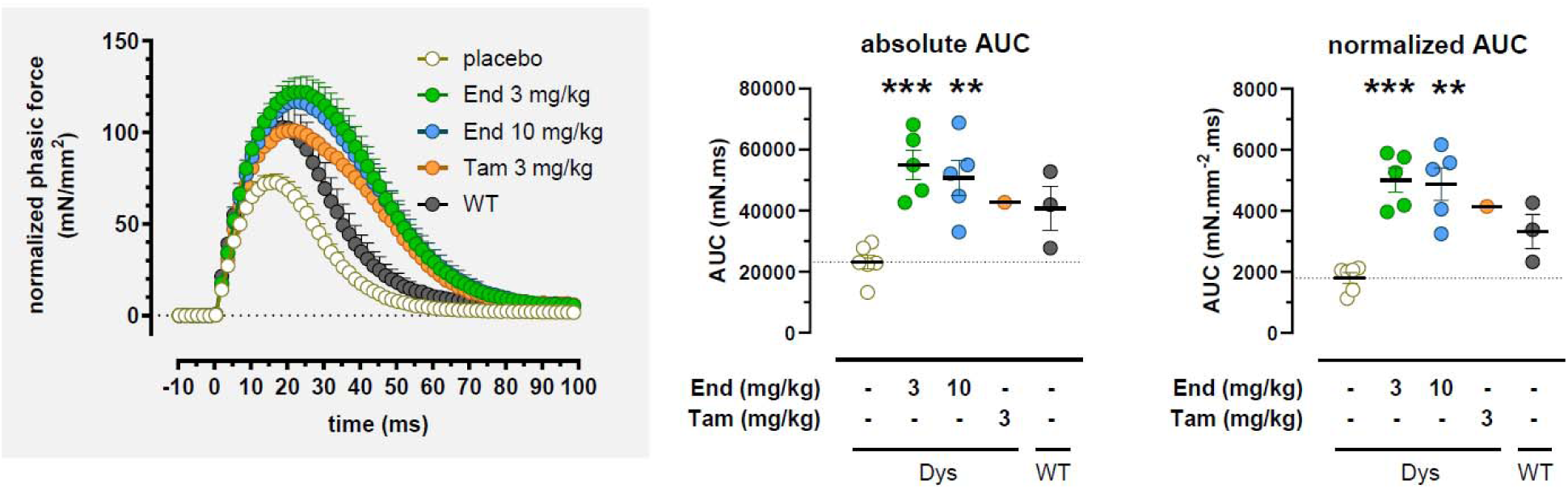
Power Output (Area Under the Curve, AUC) (Exp. 2 – Adults) Representative traces of normalized phasic force over time (left panel), and quantification of absolute (middle panel) and normalized (right panel) area under the curve (AUC) in dystrophic (Dys) mice treated with endoxifen (End) (3 or 10 mg/kg), tamoxifen (3 mg/kg), or placebo, and in wild-type (WT) controls. Each point represents an individual animal; horizontal bars indicate mean ± SEM. Endoxifen treatment increased AUC compared with placebo-treated dystrophic controls, indicating improved muscle power output, with values approaching or exceeding those observed in wild-type animals. *p*<0.05, \*\**p*<0.001, \*\*\**p*<0.0001 versus placebo-treated dystrophic controls.

### ENDX shifted contraction kinetics toward a fatigue-resistant phenotype

ENDX altered muscle contraction kinetics in adult *mdx^5Cv^* mice. Treated animals showed increased time-to-twitch peak and prolonged half-relaxation time relative to dystrophic placebo controls. This slower contraction-relaxation profile is consistent with a shift toward a more oxidative, fatigue-resistant muscle phenotype and aligned with the observed improvement in motor performance and contractile output (Figure 12).

**Figure 12.**
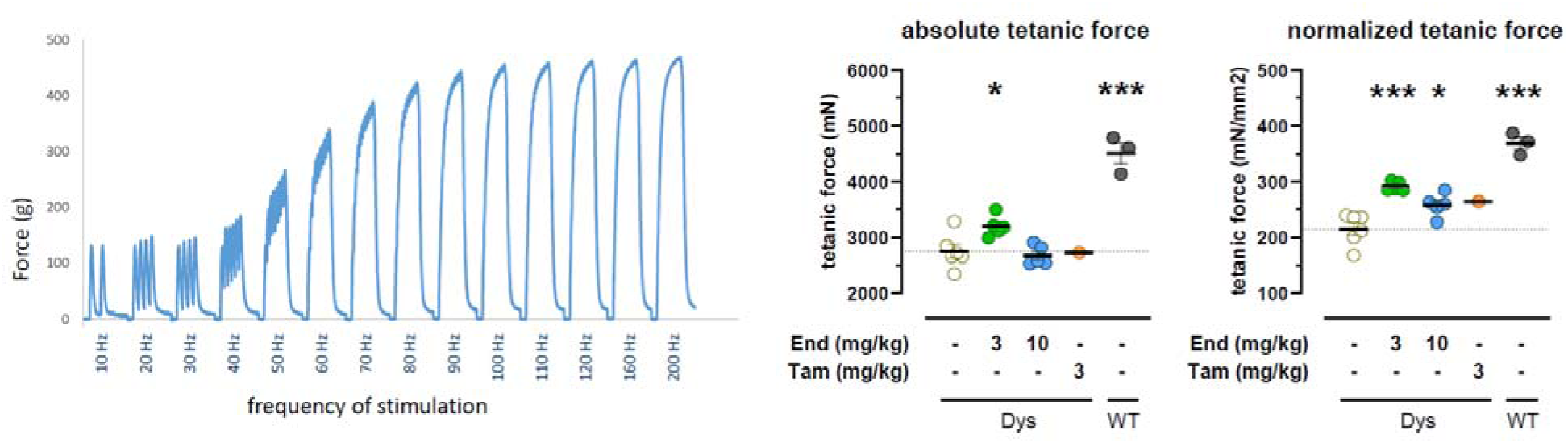
Tetanic Force (Exp. 2 – Adults) Representative trace of force generation in response to increasing stimulation frequency (left panel), and quantification of absolute (middle panel) and normalized (right panel) tetanic force in dystrophic (Dys) mice treated with endoxifen (End) (3 or 10 mg/kg), tamoxifen (3 mg/kg), or placebo, and in wild-type (WT) controls. Each point represents an individual animal; horizontal bars indicate mean ± SEM. Endoxifen treatment increased tetanic force compared with placebo-treated dystrophic controls, indicating improved maximal muscle force, with partial normalization toward wild-type values. \**p*<0.05, \*\*\**p*<0.0001 versus placebo-treated dystrophic controls.

**Figure 13.**
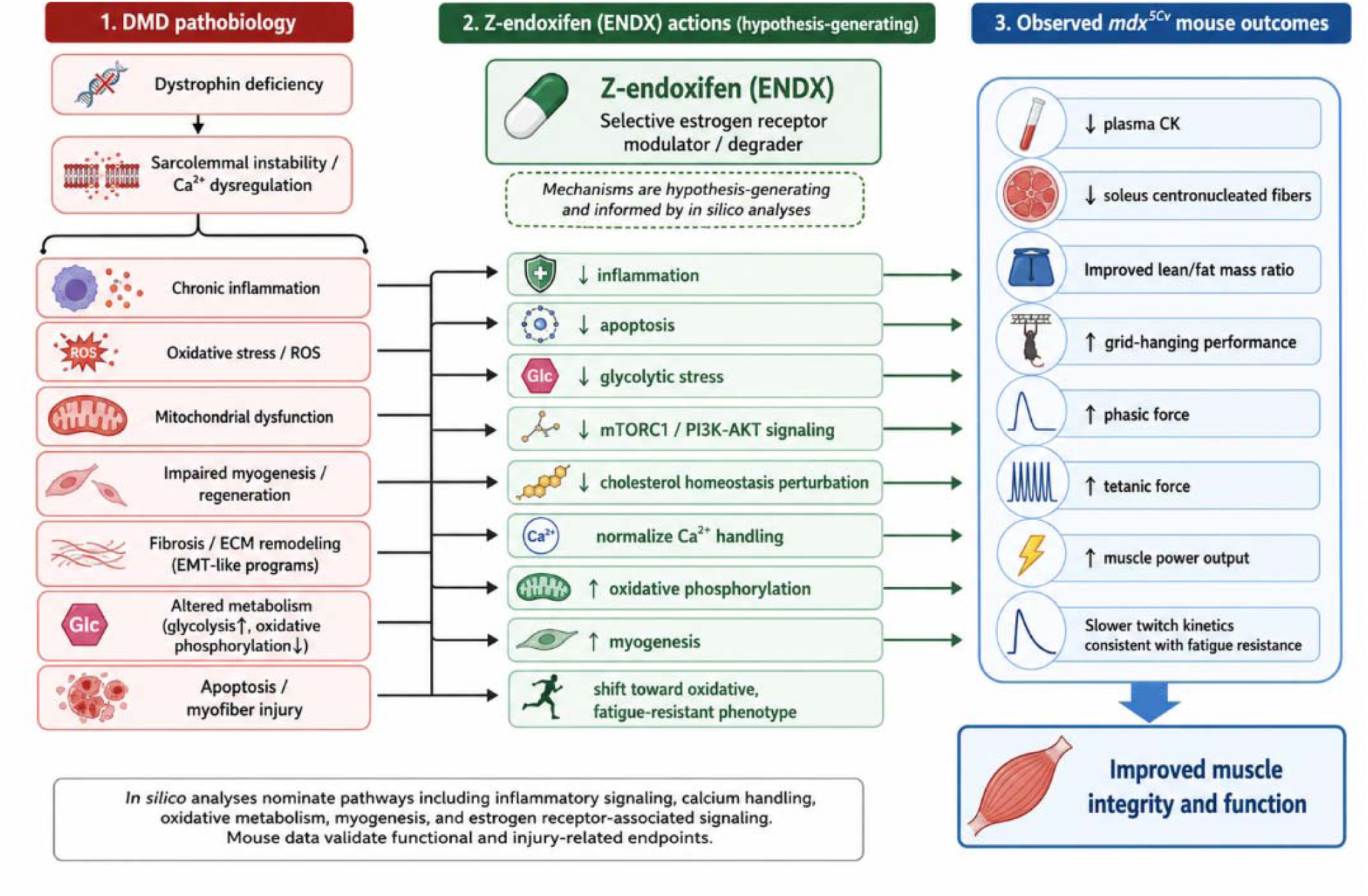
Proposed mechanistic model of Z-endoxifen activity in Duchenne muscular dystrophy.

### ENDX improved maximal tetanic force

Untreated dystrophic mice exhibited substantially reduced tetanic force compared with wild-type animals. ENDX significantly increased normalized tetanic force, with improvements of approximately 27–50% relative to dystrophic placebo controls. These findings indicate enhanced maximal force-generating capacity in ENDX-treated dystrophic muscle. Tamoxifen produced directionally similar effects, but confirmatory interpretation was limited by the small number of tamoxifen-treated animals (Figure 14).

## Discussion

The present study identifies ENDX as a promising disease-modifying candidate for Duchenne muscular dystrophy, with therapeutic activity observed across both early and established stages of dystrophic disease in the *mdx^5Cv^* mouse model. ENDX was well tolerated across the evaluated dose range and produced consistent improvements in structural, biochemical, behavioral, and functional endpoints. Collectively, these findings suggest that ENDX may act on core downstream consequences of dystrophin deficiency, including myofiber injury, regenerative remodeling, altered body composition, impaired contractile function, and reduced motor performance.

A key strength of this study was the evaluation of ENDX in two biologically distinct phases of dystrophic disease. In juvenile *mdx^5Cv^* mice, treatment was initiated during the early postnatal window of prominent myonecrosis, when dystrophic muscle first undergoes substantial cycles of degeneration and regeneration. During this early phase, ENDX favorably shifted body composition toward wild-type lean and fat mass ratios, reduced plasma creatine kinase activity, and decreased the burden of centronucleated fibers in the soleus muscle. These findings are consistent with attenuation of early muscle membrane damage and reduced regenerative turnover. Because early myonecrosis contributes to the cumulative pathological burden in DMD, the ability of ENDX to reduce indices of early muscle injury suggests potential utility as an intervention that could preserve muscle integrity before irreversible fibrotic remodeling becomes dominant (Grounds et al., 2020; Tidball & Wehling-Henricks, 2005).

Importantly, ENDX also demonstrated functional benefit in adult *mdx^5Cv^* mice with established dystrophic pathology. Adult dystrophic mice treated with ENDX showed improved grid-hanging performance, with values restored toward those observed in wild-type controls. This behavioral improvement was supported by direct ex vivo measurements of triceps muscle contractile function. ENDX restored absolute phasic force to wild-type-comparable levels, increased normalized phasic force, improved normalized tetanic force, and enhanced integrated muscle power output. These convergent behavioral and physiological findings indicate that ENDX does not merely alter histological or biochemical markers, but produces measurable improvements in force generation and motor function, suggesting protective muscle adaptation to ENDX.

The observed changes in contraction kinetics provide additional insight into the potential biological effects of ENDX on dystrophic muscle. ENDX prolonged twitch time-to-peak and half-relaxation time, suggesting a shift toward slower contractile kinetics. In the context of dystrophic muscle disease, this pattern may reflect remodeling toward a more oxidative, fatigue-resistant phenotype (Hardee et al., 2020). Such a shift could be clinically relevant because DMD is characterized not only by reduced maximal strength, but also by progressive fatigability and impaired endurance (Duan et al., 2021; Hardee et al., 2020). Although additional mechanistic studies are required, the combination of improved force production and slower, fatigue-resistant contractile behavior supports the hypothesis that ENDX may improve both the quality and durability of muscle function.

Complementary in silico analyses support a mechanistic rationale for the functional benefits observed with ENDX in dystrophic muscle. Integration of DMD skeletal-muscle transcriptomic signatures with ENDX-regulated gene signatures identified substantial overlap, with 3,621 genes shared between the DMD skeletal-muscle and ENDX datasets and approximately two-thirds of these genes altered in the direction opposite to disease. Pathway-level analyses further suggested that ENDX may counteract several DMD-associated processes, including inflammatory signaling, apoptosis, mTORC1/glycolytic remodeling, and impaired oxidative/myogenic programs (Figure 15). These predictions are consistent with the present in vivo findings, in which ENDX reduced indices of early myofiber injury, improved motor performance and force generation, and shifted contraction kinetics toward a slower, fatigue-resistant phenotype. Because these computational analyses were derived from public and cross-context datasets, they should be interpreted as hypothesis-generating; nevertheless, they nominate inflammation, calcium handling, oxidative metabolism, myogenesis, estrogen receptor signaling, PKC-related pathways, and selected transcriptional regulators as priority mechanisms for confirmation in ENDX-treated dystrophic muscle.

The tolerability profile observed in this study further supports the translational potential of ENDX. Across juvenile and adult studies, ENDX was not associated with treatment-related morbidity, mortality, or overt organ toxicity. No meaningful adverse effects were observed on skeletal muscle, kidney, diaphragm, or paraspinal muscle weights, and the modest changes in relative liver weight were not dose-dependent or associated with gross abnormalities. These findings are encouraging given the chronic nature of DMD treatment, where long-term tolerability is essential. However, the current data should be interpreted as supportive rather than definitive, and future studies should include expanded toxicology, pharmacokinetic/pharmacodynamic characterization, reproductive and endocrine safety assessments where appropriate, and longer-duration dosing studies.

From a clinical translational perspective, ENDX is particularly attractive because it is the pharmacologically active metabolite of tamoxifen and functions as a selective estrogen receptor modulator/degrader. Prior evidence supporting tamoxifen-like agents in dystrophic muscle provides a rationale for targeting estrogen receptor-associated pathways in DMD, while ENDX may offer potential advantages due to its greater pharmacologic potency and direct activity (Botti et al., 2022; Dorchies et al., 2013). In this study, ENDX produced evidence of functional benefit at doses comparable to or lower than those used for tamoxifen, although interpretation of direct superiority is limited by the small tamoxifen comparator group. Further head-to-head studies with adequately powered comparator arms will be important to determine whether ENDX provides superior efficacy, improved tolerability, or a wider therapeutic window relative to tamoxifen.

The translational relevance of these findings is strengthened by the breadth of endpoints improved by ENDX. Plasma creatine kinase reduction may reflect decreased systemic muscle injury, histological improvement suggests reduced degeneration-regeneration cycling, body composition changes indicate broader effects on muscle and metabolic phenotype, and ex vivo contractility confirms direct improvement in muscle force-generating capacity. These endpoints align with clinically meaningful domains in DMD, including preservation of muscle integrity, improved motor performance, reduced fatigue, and maintenance of functional capacity. The improvement in grid-hanging performance, while a mouse-specific behavioral assay, supports the possibility that ENDX could translate into benefits in patient-relevant outcomes such as endurance, strength, ambulation, upper-limb performance, or delayed functional decline.

ENDX may also have potential as part of a combination treatment strategy. Current and emerging DMD therapies include corticosteroids, exon-skipping approaches, gene therapy, microdystrophin strategies, anti-inflammatory agents, anti-fibrotic therapies, and muscle anabolic or regenerative approaches (Duan et al., 2021). Because ENDX targets downstream pathological processes rather than the primary dystrophin mutation itself, it could theoretically complement mutation-specific or dystrophin-restoring therapies. A therapy that improves muscle resilience, reduces injury, and enhances contractile performance may be valuable either as a standalone disease-modifying agent or as an adjunct designed to preserve muscle quality in conjunction with other palliative therapies and genetic therapies that restore dystrophin expression. Future studies should explore the potential of combining ENDX with corticosteroids such as prednisolone and vamorolone.

Separate studies should assess ENDX in combination with emerging dystrophin-targeted therapies. These studies could determine whether the combinations provide additive or synergistic benefits.

Several limitations should be acknowledged. The adult study included relatively small group sizes, particularly for the tamoxifen comparator group, which limits the strength of conclusions regarding efficacy and in particular comparative efficacy. Some endpoints showed directional improvements that require confirmation in larger, adequately powered studies. The present analysis also focused primarily on functional, biochemical, and selected histological outcomes; deeper mechanistic evaluation will be needed to define the molecular pathways through which ENDX modifies dystrophic muscle pathology. Future studies should assess inflammatory signaling, fibrosis, calcium handling, oxidative metabolism, mitochondrial function, fiber-type composition, estrogen receptor pathway engagement, and markers of regeneration and muscle stem cell activity. Additional evaluation in diaphragm and cardiac muscle will also be important, given the major contribution of respiratory and cardiac complications to DMD morbidity and mortality (Birnkrant et al., 2018).

In conclusion, ENDX was well tolerated and produced therapeutic benefit across early and chronic phases of dystrophic disease in *mdx^5Cv^* mice. Treatment reduced markers of early myonecrosis, improved body composition, restored motor performance, normalized phasic muscle force, enhanced tetanic force and power output, and shifted contraction kinetics toward a slower, fatigue-resistant phenotype. These findings support ENDX as a compelling candidate for continued translational development in Duchenne muscular dystrophy. Future work should focus on confirming efficacy in larger preclinical studies, defining dose-response and exposure-response relationships, establishing long-term safety, evaluating effects on respiratory and cardiac muscle, and determining how ENDX may integrate with current and emerging DMD therapeutic strategies.

## Notes

### Competing Interest Statement

Steven C. Quay is Chief Executive Officer of Atossa Therapeutics, Inc., and H. Lawrence Remmel serves on its Board of Directors. Sandra S. Hammer and Scott M. Blackburn are employees of Atossa Therapeutics, Inc. Olivier M. Dorchies and Laurence A. Neff received research funding from Atossa Therapeutics, Inc. to conduct the work reported in this manuscript. The authors declare no other competing interests related to this work.

### Summary of Updates

Author affiliation has been updated to accurately reflect their current institutional association.

